# The Role of Dopamine in Evoked Pain Dynamics

**DOI:** 10.64898/2026.12.15.773351

**Authors:** Andrew D Vigotsky, Rami Jabakhanji, Paulo Branco, Lejian Huang, Alyson M Engle, Marwan N Baliki, A Vania Apkarian

**Affiliations:** Department of Biomedical Engineering, Northwestern University, Evanston, IL; Department of Statistics & Data Science, Northwestern University, Evanston, IL; Department of Neuroscience, Northwestern University, Chicago, IL; Center for Translational Pain Research, Northwestern University, Chicago, IL; Department of Anesthesiology, Northwestern University, Chicago, IL; Department of Physical Medicine & Rehabilitation, Northwestern University, Chicago, IL; Shirley Ryan AbilityLab, Chicago, IL

**Keywords:** pain, offset analgesia, circuit motif, valence, punishment, reward, nucleus accumbens, dopamine, dynamics, fMRI, methylphenidate

## Abstract

Pain is a dynamic experience with complex history dependencies. These dynamics are exemplified by offset analgesia, a pain psychophysics phenomenon characterized by pain relief following a slight reduction in the intensity of an ongoing noxious stimulus. Although central mechanisms are sufficient for offset analgesia, its mediating circuits remain elusive. Here, we combined computational modeling, human neuroimaging, and a pharmacological perturbation to test whether mesolimbic dopamine circuits govern the pain dynamics of offset analgesia. First, we developed a circuit motif-inspired “valence competition model,” which captured the salient dynamics of offset analgesia. Second, we assessed nucleus accumbens (NAc) activity while participants received a stimulus that would elicit offset analgesia. Surprisingly, NAc activation was *negatively* related to the valence competition model. Finally, in a crossover drug study, blocking dopamine reuptake with methylphenidate did not appreciably alter offset analgesia’s dynamics relative to the placebo. Our findings challenge the dopaminergic hypothesis of offset analgesia.

## 1.0 Introduction

Cutaneous nociception encodes noxious stimuli and facilitates protective behaviors ^1-3^. These protective behaviors are commonly aversive and emerge at multiple levels of the central nervous system (CNS). For instance, early integration within the spinal cord mediates spinal withdrawal reflexes ^4,5^, like how a child will quickly withdraw her hand upon touching a hot stove, which decreases the risk of tissue injury. Additionally, brain-mediated aversive learning enables animals to avoid dangerous stimuli in the future ^6^—once the child burns herself on the hot stove, she will not touch it again ^7^. These scenarios are simple, intuitive, and easy to understand, and they emblematize classical views of nociceptive function and its putative ethological value. They are also limited, however, in that they seem to consider just one type of an interaction with a noxious object—a brief, salient, escapable event—and do not consider what happens during and after the escape.

In everyday life, noxious stimuli often evolve over time. For example, when cooking, one may withstand a hot cookie sheet for more time than is comfortable, put it down briefly, and pick it up again. This waxing and waning indicate there may be other aspects of nociception to consider ^8^, as temporally evolving stimuli can yield neural and perceptual dynamics that would not be predicted from static stimuli ^9,10^. In the pain psychophysics literature, one such example of this is *offset analgesia*—a phenomenon in which a slight decrease in the intensity of a noxious heat stimulus produces a disproportionate decrease in pain ^8^ (**Figure 1a,b**). This is remarkable since pain, commonly believed to be important for survival and a sensation said not to habituate ^11^, dissipates despite the presence of a noxious stimulus.

**Figure 1.**
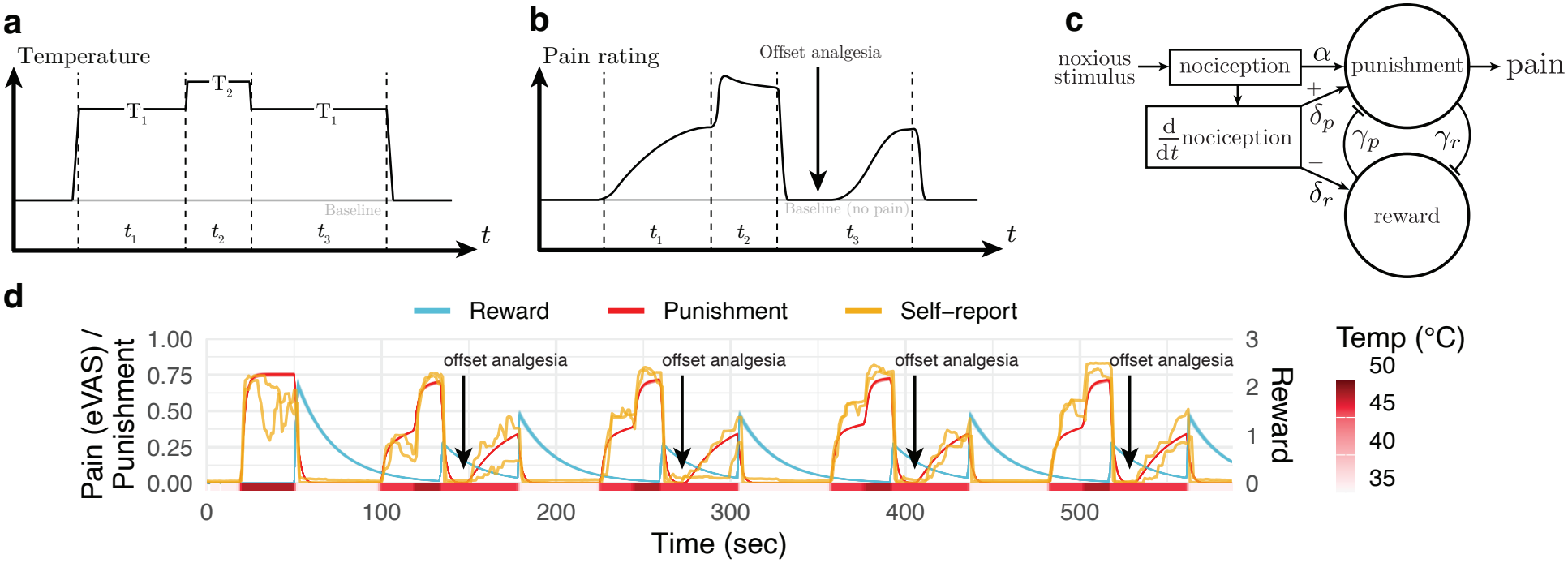
Construction and Evaluation of the Valence Competition Model for Offset Analgesia. (**a**) The typical offset analgesia stimulus profile begins with a moderate-intensity noxious heat stimulus with temperature *T*_3_ (*t*_1_ period), which increases to *T*_2_ after several seconds (*t*_2_ period). After several seconds of delivering *T*_2_, the temperature decreases back to *T*_1_ (*t*_3_ period). (**b**) Pain reported during the *t*_1_ period is low to moderate, and pain increases when the temperature increases (*t*_1_ → *t*_2_). When the temperature drops in the *t*_3_ period, the pain decreases disproportionately. This disproportionate decrease is called offset analgesia ^8^. NB: (a) and (b) are illustrated schematics. (**c**) Circuit motif of the Valence Competition Model. To explain the dynamics of offset analgesia shown in (a) and (b), we constructed a circuit motif hypothesis. The circuit depicts a noxious stimulus as input, which is transduced by nociceptors into nociception. This nociception is input to DA circuits that encode punishment. The time derivative of this nociception is also used—the positive derivative is fed into punishment DA circuits, while the negative derivative is fed into reward DA circuits. The model assumes that (1) pain scales with punishment DA circuit activation and (2) reward and punishment circuits compete with one another. (**d**) Offset analgesia and model output of a representative participant. Estimated punishment (red, left axis) and reward (blue, right axis) time series (50 posterior draws of each) from the valence competition model are plotted alongside the pain ratings (yellow, left axis) from two trials. The bottom of the plot depicts the heat stimulus profile for the representative participant.

Since offset analgesia was discovered nearly two decades ago, its mechanisms have been of broad interest to the pain neuroscience community. Initially, there was considerable interest in opioidergic mechanisms—a logical starting place given the role of opioids in endogeneous analgesia ^12,13^—but ultimately, this was not supported by pharmacological studies ^14-16^. Despite this, some progress has been made. Petre *et al*. ^9^ and Sprenger et al. ^17^ demonstrated that offset analgesia could be elicited across dermatomes, indicating that central mechanisms are sufficient.

In their original paper, Grill and Coghill ^8^ speculated that offset analgesia may serve to “reinforce escape behavior.” Reinforcement is a canonical characteristic of midbrain dopamine (DA) circuits ^18^, and this viewpoint aligns with other work in the pain literature. Upon cessation of a noxious or aversive stimulus, a subset of ventral tegmental area (VTA) DA neurons in animal models activate ^19,20^, and in humans, this is associated with nucleus accumbens activation (NAc) ^21,22^. Although these studies examine stimulus cessation rather than decreases, an ethological case could be made for why decreases in noxious stimulus intensity should be reinforcing: If one is attempting to escape from a noxious stimulus and its intensity decreases, it can be inferred that the individual is making progress toward the escape, and this effective progress should be reinforced.

The above putative DAergic role is merely behavioral. However, there is reason to suspect VTA DA circuits may mediate analgesia as well. VTA DA neurons—especially those projecting to NAc—encode valence and govern motivated behavior ^20,23-30^. But how can DAergic VTA→NAc projections encode seemingly opposing valences (positive versus negative) and corresponding behaviors (appetitive versus aversive)? These DA projections are heterogeneous, consisting of distinct subtypes ^26,28,31-36^, which could explain why some DA neurons encode positive valence or reward while others encode negative valence or punishment ^26,28^. The mutual exclusivity of positive and negative valence may suggest that positively and negatively valenced DA neurons are opponent processes such that (1) activation of positively valenced DA neurons results in the inhibition of negatively valenced DA neurons and (2) activation of negatively valenced DA neurons results in the inhibition of positively valenced DA neurons.

Opponent valence neural processes have been suggested to mediate pain relief expectations and underlie pleasure and pain ^37,38^, and several circuit motifs have been suggested ^39^. These assume that negative valence is necessary for pain, and similarly, positive valence is necessary for pleasure. A circuit in which positively and negatively valenced DA circuits compete with one another is in line with these previous accounts and may form a DAergic basis for offset analgesia.

In this work, we formalize and test the DAergic hypothesis of offset analgesia. We start by formalizing a DAergic circuit hypothesis and testing the model predictions in a small cohort (*n =* 5). Next, we present the results of a neuroimaging experiment (*n* = 20) to assess whether NAc activity can be explained by our model. Finally, we assess whether blocking DA reuptake influences the dynamics of offset analgesia (*n* = 14).

## 2.0 Results

### 2.1 A Dopaminergic Model

To formalize our DAergic hypothesis of pain dynamics, we constructed a circuit-motif model (**Figure 1c**). This model hypothesizes that a valence-encoding DA circuit comprised of two competing nodes—punishment and reward—mediates pain dynamics. We term this the *valence competition model*.

In the valence competition model, punishment VTA DA neurons encode the amount and positive temporal derivative of nociceptive input ^40^. It was assumed that punishment VTA DA neurons are pro-nociceptive, like ON cells in the RVM. Punishment VTA DA neurons mediate aversive behavior ^24^; pro-nociceptive effects could be one instance of this, which would heighten the sensitivity of an organism to high-risk stimuli to facilitate aversion.

In contrast to the punishment-like DA neurons, it was assumed that reward-like DA neurons encode decreases in nociception (*i*.*e*., the negative temporal derivative). This would positively reinforce escape behavior, further decreasing the intensity of the noxious stimulus. Consistent with this notion are observations that a subset of DA neurons activate at the cessation of a noxious or aversive stimulus ^19,20^. It was assumed that these reward-like DA neurons would exert anti-nociceptive effects, similar to OFF cells in the RVM. Such effects could be mediated, for example, by descending modulatory pathways ^41^.

Importantly, punishment- and reward-like DA neurons were assumed to interact via inhibitory medium spiny neurons (MSNs) in NAc. Punishment-like DA neurons indeed inhibit reward-like DA neurons ^30^; however, the complementary circuit has not been identified, making this link a critical assumption of the circuit motif in **Figure 1c**. This circuit hypothesis gives rise to coupled first-order ordinary differential equations:

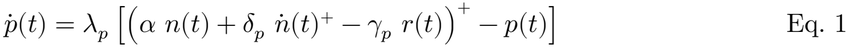

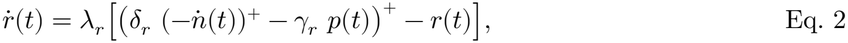

where *p*(*t*) is the punishment node and *r*(*t*) is the reward node, which are functions of time *t*; *λ*’s are rate constants; *α* is the effect of nociception *n*(*t*) on punishment; *δ*’s are the effects of changes in nociception (temporal derivatives) on punishment and reward; and *γ*’s are inhibitory weights, which form the “competition” component of the model. Additional model details are provided in the *Methods*.

### 2.2 Pain Dynamics of Offset Analgesia

To evaluate how well the valence competition model can explain offset analgesia, we recruited five young, healthy participants. In a single session, we placed a thermode on each participant’s forearm and delivered two noxious heat stimulus trains that would elicit offset analgesia. While receiving the stimuli, the participants rated their pain using a finger-span potentiometer (electronic visual analog scale, eVAS). We fit the valence competition model to the pain ratings from each participant (see *Methods*).

Trace plots from each fit (not shown) revealed good mixing without aberrant behavior, corroborated by 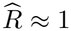 for each parameter. The posterior expectations of the valence competition model fit the data well, with the punishment node capturing the salient dynamics of offset analgesia (**Figure 1d**), *i*.*e*., accounting for 80–93% of the variance in pain ratings. In contrast to phenomenological models of offset analgesia ^42,43^, the valence competition model represents a plausible, *a priori* hypothesized circuit mechanism that can physiologically explain the etiology of offset analgesia.

### 2.3 Nucleus Accumbens Dynamics During Offset Analgesia

Capturing the dynamics of offset analgesia is a necessary but not sufficient condition for the proposed DAergic hypothesis. There is likely a multiplicity of circuit architectures—let alone model weights ^44^—that can give rise to offset analgesia-like dynamics. Moreover, similar circuit mechanisms may exist elsewhere in the CNS, such as the amygdala ^45,46^, and these dynamics may not be attributable to the proposed DAergic mechanisms ^39^. Thus, experimental evidence is needed to validate the valence competition model. Therefore, we evaluated how well the valence competition model captures NAc BOLD dynamics during an offset analgesia task. This involved fitting the valence competition model using each participant’s pain ratings and using the resulting posterior estimates to explain NAc BOLD signals. Notably, in our primary analysis, we treat the NAc as a heterogeneous structure, allowing each node of the valence competition model (punishment and reward) to have weights that vary smoothly (linearly) across the NAc.

We recruited 20 healthy participants to undergo brain imaging while receiving a stimulus that elicits offset analgesia. These participants did not rate their pain while in the scanner—instead, the task was repeated in a mock scanner to provide ratings. This prevents the rating task from confounding the BOLD signal.

#### Pain ratings

On average, pain ratings from outside the scanner showed appreciable offset analgesia, as evidenced by the large, transient decrease in pain ratings at the beginning of *t*_3_ (**Figure 2a**).

**Figure 2.**
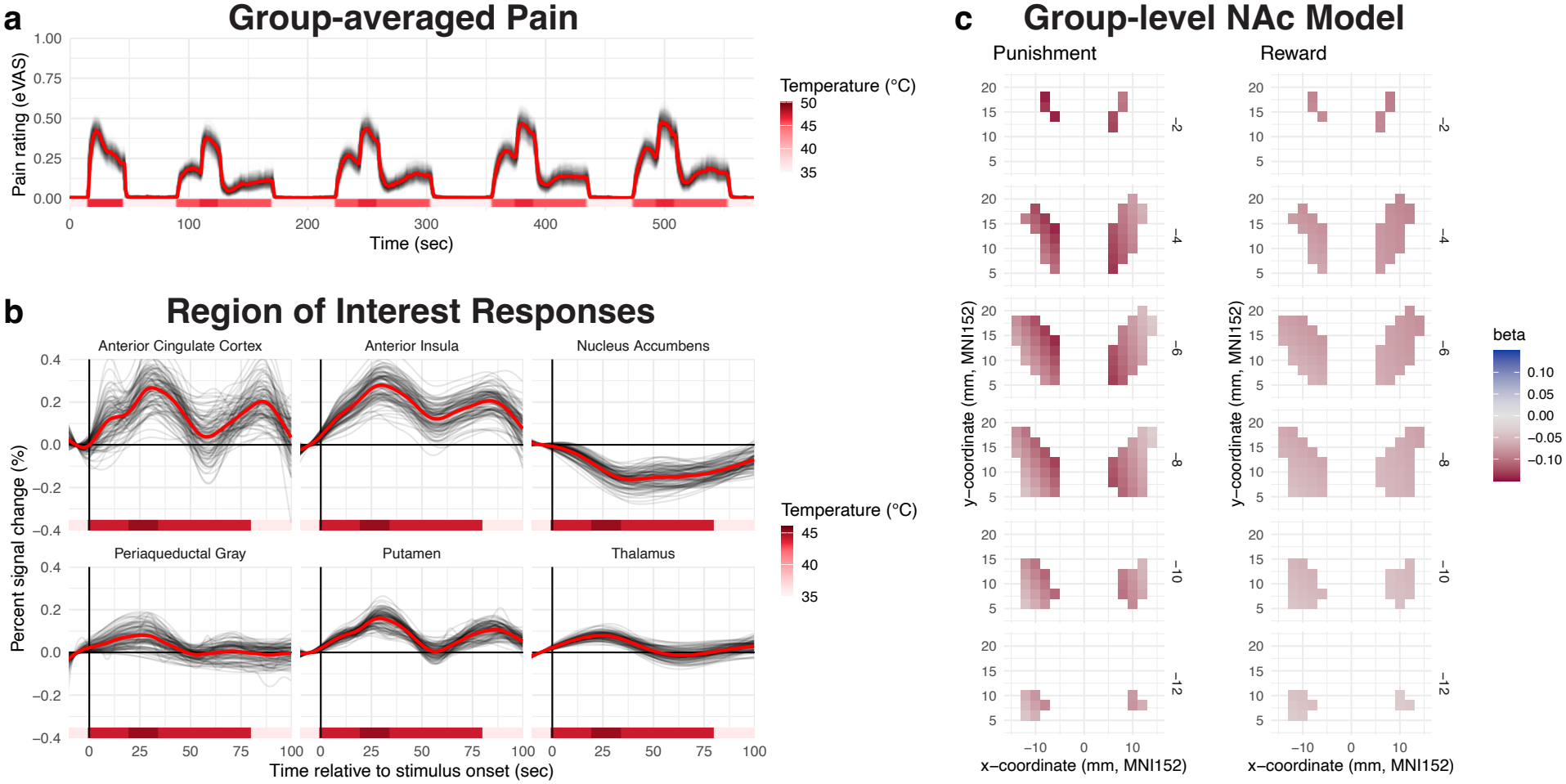
Offset analgesia and brain responses in the neuroimaging group. **(a**) Average pain ratings from the offset analgesia protocol. The pain ratings from outside of the scanner were averaged across both trials and individuals (red line). Uncertainty around the group average pain ratings (black lines) are depicted by the bootstrap distribution—i.e., resampling participants with replacement. (**b**) Stimulus-triggered averaging of BOLD time series. Relative changes in BOLD activity are plotted relative to the stimulus for six different regions of interest. The anterior cingulate cortex, anterior insula, and putamen have bimodal activations in response to the heat stimulus. The thalamus and periaqueductal gray had transient activations during the early part of the stimulus. In contrast, the nucleus accumbens had a small but consistent deactivation. (**c**) Valence competition model mapped onto NAc. The two nodes of the valence competition model, punishment and reward, were used to explain NAc activation as a function of space. Both punishment and reward had a tendency to result in NAc deactivation rather than activation. The punishment node had a weak spatial structure; on average, there was more deactivation in the medial NAc. The spatial topography of reward deactivation was less clear.

#### Region of Interest Analysis

Stimulus-triggered averaging can reveal the time course of a signal in response to a stimulus without assuming the shape of the response. To achieve this, penalized splines were employed to regularize the shape of the response while maintaining a flexible form and allowing for covariate adjustments. The results are shown in **Figure 2b**. The anterior cingulate cortex, anterior insula, and putamen exhibited bimodal activation, with an early peak at approximately 30 sec after the onset of the stimulus and a late peak shortly after the cessation of the stimulus. The periaqueductal gray and thalamus demonstrated slight activations during the early phase of the stimulus (∼ 25 sec), which diminished during the later part of the stimulus. In contrast, the NAc was tonically deactivated by the stimulus.

#### Valence Competition Model

The valence competition model was fit to the pain rating data. After adjusting for baseline drifts and constraining the rate parameters, the model converged for every participant, and the posteriors of each parameter exhibited good mixing 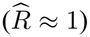. In general, the model captured the pain rating data well.

Our group and others have shown that NAc exhibits robust, spatially heterogeneous responses to the induction and cessation of a noxious stimulus ^21,22,47^. As such, the valence competition model should faithfully capture and represent the NAc BOLD dynamics that arise from a simple evoked pain task and provide a simple—though incomplete—validation of the valence competition model.

#### Spatial Mapping of Nucleus Accumbens Activation

Distinct subsets of VTA DA neurons activate at the onset and cessation of noxious stimuli ^19,20^, which is reflected in NAc BOLD activity ^21,22^. Onset-related activation is interpreted as a punishment-like signal that precipitates aversion, and cessation-related activation is said to reflect a reward-like signal that reinforces escape behavior. These observations and interpretations provide an empirical basis for the valence competition model.

The NAc is a spatially heterogeneous structure ^24,40,47^, so we estimated the NAc’s parameter topography. To do so, we used a linear spatial manifold, which allowed heterogeneity across the NAc while naturally incorporating spatial regularization and remaining computationally efficient. This analysis was performed using nociception dynamics as regressors (*i*.*e*., nociceptive input, its positive temporal derivative, and its negative temporal derivative), in addition to both components of the valence competition model (punishment and reward).

The two components of the valence competition model, punishment and reward, were used to explain NAc activity over space (**Figure 2c**). Both the punishment and the reward nodes were associated with lower NAc BOLD activity. Punishment appeared to have a modest mediolateral gradient, with medial regions displaying relatively more deactivation in response to punishment. In contrast, the reward-related deactivation was more diffuse or ambiguous.

### 2.4 Effects of Dopamine Reuptake Inhibition on Offset Analgesia

To experimentally assess how pain dynamics depend on DA circuits, we conducted a randomized, double-blind crossover drug study. Participants (*n* = 14) visited the lab twice: in one visit, they received methylphenidate (0.35 mg/kg), and in the other, they received placebo. This dose of methylphenidate should be sufficient to occupy ∼50% of striatal DA transporters ^48-50^ and, therefore, substantially increase and prolong DA availability in our circuit of interest. Forty-five minutes after drug (or placebo) consumption, we collected pain psychophysics data using a protocol like that used in the offset analgesia fMRI study (see *Methods*).

Methylphenidate was well tolerated, and no participants experienced adverse events. However, at the end of the second visit, 11 of the 14 participants (79%) correctly guessed the visit they received the drug (as opposed to the placebo).

Group-averaged pain ratings are presented in **Figure 3a**.

**Figure 3.**
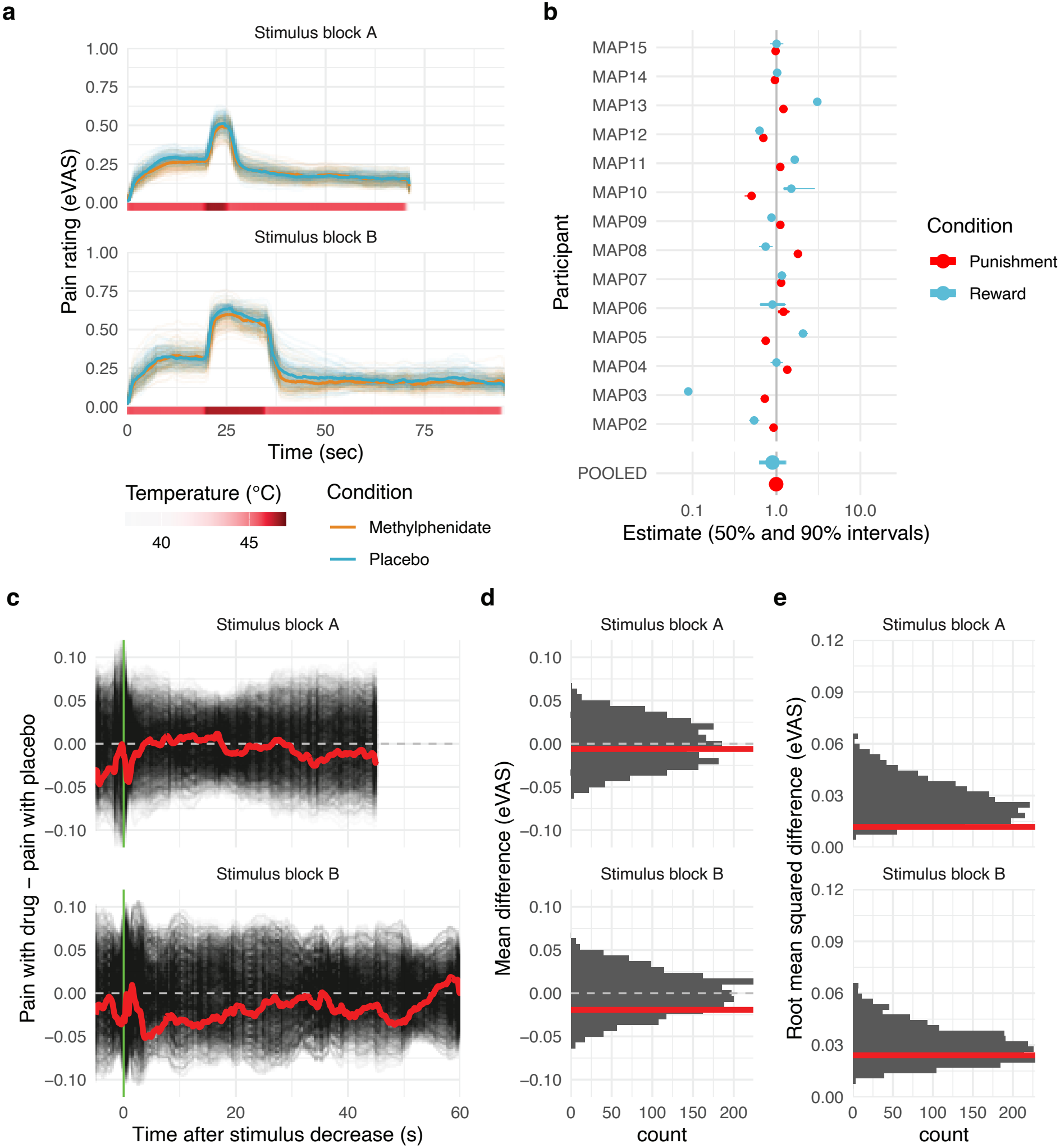
The effect of Methylphenidate on Offset Analgesia. **(a)** Pain Rating Time Series with Methylphenidate and Placebo Average pain rating time series for both stimulus block types (A and B) after participants consumed either methylphenidate or placebo. Uncertainty around the group average pain ratings (translucent lines) are depicted by the bootstrap distribution—i.e., resampling participants with replacement. **(b)** Individual and Pooled Effects of Methylphenidate on the Valence Competition Model. The punishment and reward rate parameters from the valence competition model were compared between the methylphenidate and placebo conditions. Despite large differences between individual estimates, the pooled estimates from a multivariate meta-analysis produced estimates very close to one. (**c–e**) Effect of Methylphenidate on Pain Recovery Dynamics (**c**) The average difference in pain intensity at each point in time during the recovery phase. The red line depicts the observed mean; the black lines are the null distribution, estimated via permutation; and the green line indicates where t 3 begins. Throughout the entire t 3 period, the red line is well within the null distribution. (b) The differences in (d) were collapsed (averaged) over time to obtain a mean difference during the recovery period. The red line depicts the observed mean difference, and the grey distribution is the permutation distribution of mean differences. (e) The differences in each time series in (c) were squared, averaged, and square-rooted to obtain a root mean squared difference (RMSD). The red line depicts the observed RMSD, and the grey distribution is the permutation distribution of RMSDs.

#### 2.4.1 Valence Competition Model

Since DA reuptake inhibition should alter DA decay but not necessarily rise dynamics, we modified the valence competition model to accommodate and estimate the effects of methylphenidate on decay rates. The updated model took the following form:

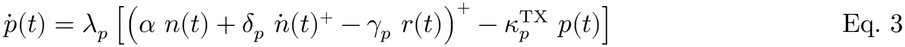

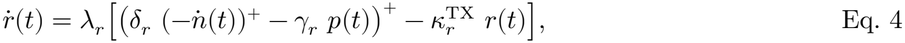

where 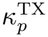 and 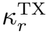 are the decay rates in the methylphenidate condition (TX = 1) relative to those in the placebo condition (*λ*_*p*_ and *λ*_*r*_, when TX = 0).

The valence competition model converged for all fourteen participants: trace plots showed good mixing, reflected by 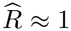, and the posterior estimates of the aversion time series captured the pain time series well.

##### Effect of Methylphenidate

Posterior estimates of the effects of methylphenidate on the punishment and reward rate constants are shown in **Figure 3b**. These estimates had considerable between-participant heterogeneity.

If methylphenidate slowed the rate constants of the valence competition model, the posteriors for the effects on the rate constants should be less than one. However, the fixed effects of the multivariate meta-analysis indicated that the drug effect on the punishment rate constant was 0.99 with a 50% CI of (0.94,1.05) and a 90% CI of (0.87, 1.14), and the effect on reward was 0.90 with a 50% CI of (0.77, 1.04) and a 90% CI of (0.62, 1.29). These effects do not suggest that methylphenidate saliently changed the model’s dynamics.

#### 2.4.2 Nonparametric Assessment of Offset Analgesia Recovery Dynamics

We permuted participants’ visits to evaluate how compatible the observed differences in recovery dynamics between methylphenidate and placebo were with the null hypothesis of no effect. The time series of differences and the associated null time series are depicted in **Figure 3c**. Stimulus blocks A and B fell well within the null distribution throughout *t*_3_. Reflecting this, the mean differences (collapsed over time) and RMSDs (collapsed over time) for both stimulus blocks were also highly compatible with the null hypothesis of no effect (**Figure 3d,e**).

## 3.0 Discussion

In this work, we instantiated the DAergic hypothesis of pain dynamics, with offset analgesia being an exemplary case, by constructing a circuit motif and testing whether the model could capture pain dynamics, mesolimbic dynamics, and whether its parameters could be perturbed by a pharmacological challenge. Although our model captured pain dynamics and NAc dynamics during a simple evoked-pain task, neuroimaging and pharmacological studies leveraging offset analgesia undermined the validity of the valence competition model. Even a less formalized version of the DA hypothesis of offset analgesia not predicated on the valence competition model is inconsistent with our pharmacological evidence. It seems DA circuits are unlikely to be the principal mediators of pain dynamics, such as offset analgesia.

### 3.1 Methodological Developments

Task-based fMRI studies, investigators typically model BOLD signals as a function of experimental parameters or participant behavior. For example, studies that deliver stimulus boxcars may regress the BOLD signal onto the stimulus vector ^51^, while studies investigating “events” may simply quantify the hemodynamic responses to those events ^52^, similar to spike-triggered averaging. An alternative approach is to use computational models to generate regressors to explain the observed BOLD signals. For instance, Seymour et al. ^53^ regressed BOLD signals recorded during an aversive conditioning task onto the output of a temporal difference model of learning and found that ventral striatum and anterior insula follow temporal difference-like dynamics. This approach, termed *model-based fMRI*, has been theorized to provide more principled insight into neural processing, as the explanatory model represents a hypothesized process rather than, for example, a stimulus vector ^54^. Importantly, the physiological interpretation of model-based fMRI is critically dependent on the model used.

Phenomenological models dominate much of the model-based fMRI literature. These models aim to capture emergent behavior rather than to provide mechanistic explanations. For instance, Mancini et al. ^55^ compared how multiple models, including Bayesian jump models and Rescorla-Wagner models, explain pain predictions and regressed BOLD signals onto the model outputs. Although these models may capture behavior or even BOLD signals, they are descriptive abstractions of emergent behavioral dynamics rather than physiological processes from which those dynamics emerge. More concretely, the Rescorla-Wagner model, for example, captures conditioning at the behavioral level without considering the neurobiological processes that drive it. In contrast to the phenomenological models that are commonly used in the model-based fMRI literature, the valence competition model was derived from a circuit motif of a hypothesized neural mechanism, making it an ideal candidate for model-based fMRI.

## 4.0 METHODS

### 4.1 Valence Competition Model

Our model (**Figure 1a**) can be conceptualized as a firing rate neural network, which encodes the average activity or firing rate of nodes in the network as opposed to the firing of individual neurons (Koch, 1999). The corresponding system of first-order ordinary differential equations is

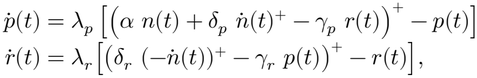

where the *⋅*^+^ operator is a ReLU (*i*.*e*., *x*^+^ = max(0, *x*)). The functions and parameters in the context of heat stimuli are presented in **Table S1** and **Table S2**, respectively. To fit this model to data, a few assumptions were made:

- *n*(*t*) = max(0, T(*t*) − *θ*), where T(*t*) is the temperature at time *t*, and *θ* is the minimum stimulus intensity (°C) that elicits pain.
- *p*(*t*) = pain(*t*), where pain ranges from 0 (no pain) to 1 (maximum imaginable pain). Moreover, experimental parameters can inform the initial conditions. In particular, if a trial starts with a pain-free stationary state, it can be assumed that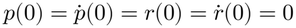
- To facilitate parameter identification, it was assumed that both inhibitory links equal 1 (*γ*_*p*_ = *γ*_*r*_ = 1). This assumption places the punishment and reward nodes on comparable scales, making the magnitude of the reward time series easier to interpret. Physiologically, it could be argued that this is reasonable since the reward and punishment DA circuits are homologous, as both arise from VTA^DA^→NAc^GABA^→VTA^DA^ loops. Although it could also be argued that these are distinct connections with different synaptic weights, in the context of this work—a preliminary exploration of the valence competition model—the homology assumption may be reasonable. Importantly, assuming equal inhibitory weights substantially improved practical identifiability.

### 4.2 Study 1: Model proof-of-principle

#### Participants

Five (2 male, 3 female) healthy participants (age = 29 ± 8 years) were recruited to obtain pain ratings during an offset analgesia task. These individuals had no history of chronic pain or psychiatric or neurological conditions, and they completed informed consent prior to participating (Northwestern University, STU00213557).

#### Stimulus Calibration

Before beginning the experiment, it was prudent to ensure the stimulus temperatures were tailored to each individual. To this end, a two-stage calibration protocol was implemented. The first stage involved delivering a relatively broad range of temperatures to a 10 cm^2^ area on the left volar forearm using a thermode (T06, QST.Lab, Strasbourg, France). These temperatures ranged from 1°C above that which activates heat-sensitive C fibers^56^ to 1°C below that which induced blistering during pilot testing (*i*.*e*., self-experimentation).

Each participant was asked to provide their ratings verbally based on the following instructions:

> *You will feel a series of hot, painful sensations on your forearm. After each stimulus, rate the intensity of the pain you feel on a scale from 0 to 10, with 0 being no pain and 10 being the most pain imaginable. Do not rate the temperature*.

Once the participant stated that they understood the instructions and were ready to begin, 10 sec heat pulses were delivered in the following order: 43, 47, 44, 42, and 48°C, with an inter-stimulus interval of 15 sec. After each pulse, the participant provided a pain rating on a 0–10 scale. These temperatures and the corresponding pain ratings were used to inform the second calibration stage.

Offset analgesia requires the use of two temperatures: one that elicits moderate pain (*T*_1_) and a second that elicits high pain (*T*_2_) (Figure 1.1). The aim of the second calibration stage was to obtain a more precise stimulus-response mapping (*i*.*e*., temperature–pain), from which *T*_1_ and *T*_2_ could be chosen. The stage one outcomes served to provide upper (*T*_max_) and lower (*T*_min_) bounds for the temperatures *T* that were delivered during the second calibration stage:

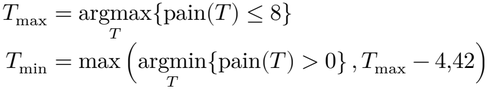

The second calibration stage relied on the same instructions, thermode, stimulus durations, and inter-stimulus intervals as the first stage. Each temperature *T* ∈ ℤ : *T*_min_ ≤ *T* ≤ *T*_max_ was delivered three times, and the order of the temperature pulses was randomized. *T*_1_ was chosen to be the highest temperature that did not exceed an expected pain of 5/10, and *T*_2_ was chosen to be the highest temperature that did not exceed an expected pain of 8/10.

#### Offset Analgesia Protocol

Each participant lay supine on a flat surface, with their head on a cushion and a mirror in front of their face, which allowed them to see a computer monitor. A finger-span potentiometer was attached to their right thumb and index finger to record pain ratings over time. Closing their fingers increased the resistance and decreased the measured voltage (low pain), and opening their fingers did the opposite (high pain). Before beginning, the participant opened and closed their fingers to provide the voltage limits corresponding to minimum (0) and maximum (100) pain (electronic visual analog scale, eVAS). Throughout the experiment, the participant received visual feedback on a computer screen, calibrated to the voltage limits. When the participant rated 0 pain, the bar was at the bottom of the screen, and when the participant rated 100 pain, the bar was at the top of the screen— the bar moved in “real-time” to match the finger position of the participant.

The same thermode used in the calibration trials was secured to the left volar forearm using cohesive bandages. Before beginning, the participant was read the following instructions:

> *You will feel a hot, painful sensation on your forearm. Please rate the intensity of the pain you feel. Do not rate the temperature. Your fingers should touch when you do not feel any pain and should be farthest apart when you experience the most amount of pain imaginable. In other words, 0 is no pain, and 100 is the most amount of pain imaginable*.

The protocol began after the participant confirmed understanding the instructions.

Each of the two offset analgesia protocols or “stimulus trains” consisted of five distinct stimulations with inter-stimulus intervals of 45 ± 5 sec. The first stimulation was 30 sec of *T*_2_, which was intended to ensure that participants were not startled by the offset analgesia stimulus blocks. The next four stimulations were temperature profiles that would elicit offset analgesia. Each offset analgesia stimulus block contained three periods: *t*_1_, *t*_2_, and *t*_3_. During *t*_1_, *T*_1_ was delivered for 20 sec; during *t*_2_, *T*_2_ was delivered for 15 sec; and during *t*_3_, *T*_1_ was delivered for 45 sec (**Figure 1a,b**). During the offset analgesia protocol, eVAS pain ratings were collected at 200 Hz (D/A Box, QST.Lab, Strasbourg, France) using a custom data collection program (LabVIEW, National Instruments, Austin, TX).

#### Preprocessing of Pain Rating Data

The pain rating data were downsampled from 200 Hz to 10 Hz by averaging a “jumping window” of 20 time points. In contrast to a sliding window, each averaging bin is independent because it does not overlap with other averaging bins, thereby precluding downsampling from necessarily introducing autocorrelation. For example, the average pain during time points 1–20 from the original time series became the pain for the new time point 1; the average pain during time points 21–40 from the original time series became the pain for the new time point 2; and so on. The resulting 10 Hz time series were used for analysis.

#### Model Fitting

It was assumed that the observed pain ratings *y*(*t*) were sampled from a normal distribution,

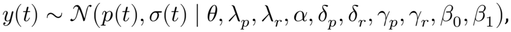

where the standard deviation σ(*t*) = *β*_0_ + *β*_1_*p*(*t*) was expected to be relatively stable when pain ratings were low (or zero) and become noisier as the pain increased. To overcome identifiability issues, we specified informative priors to facilitate convergence. The priors used, along with brief descriptions of their rationales, are described in **Table S3**.

The valence competition model was fit using Stan ^57^. The model was fit to each participant separately, and the two stimulus trains from each participant were fit together. That is, the parameters were assumed to be identical across trials because the model was presumed to represent a reliable physiological process, and across-trial reliability was not of interest; however, it may be fruitful to consider in future work. Numerical integration of the valence competition model was performed within Stan using the Euler method, which was sufficient as long as the rate constants *λ*_*p*_ and *λ*_*r*_ were less than 10 s^−1^. For each model, four Markov chains were run with a maximum tree depth of 13, each with 1,000 warmup iterations and 1,000 sampling iterations, resulting in a posterior distribution of 4,000 estimates of each parameter and time series (*p*(*t*) and *r*(*t*)).

Model fits were assessed using posterior predictive checks. In addition to ensuring good mixing 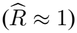, this involved comparing the posterior of *p*(*t*) to the observed pain(*t*) both qualitatively (graphically) and quantitatively. Two quantities were calculated: root mean square error (RMSE) and the coefficient of determination (*R*^2^).

### 4.3 Study 2: Nucleus Accumbens Activation Dynamics

#### Participants

Twenty (11 male, 9 female) healthy participants (age = 29 ± 4 years) were recruited to participate. All participants were required to be between the ages of 18 and 65 years; able to proficiently read, speak, and understand English to complete the questionnaires and follow directions; and healthy, including 1) pain-free without a history of chronic pain; 2) free from neurological impairment and psychiatric illness, including anxiety, tension/agitation, Tourette’s, and motor tics; 3) free from substance abuse disorder; 4) free from glaucoma; 5) free from heart conditions; 6) are not taking monoamine oxidase inhibitors; and 7) have a BMI under 30 kg *⋅* m^−2^. Individuals with metal in their bodies, including devices such as heart pacemakers, artificial heart valves, metal implants (*e*.*g*., ear implants), bullet fragments, chemotherapy or insulin pumps, or any other metal (*e*.*g*., clips or rings), were excluded. Participants completed informed consent before participating (Northwestern University, STU00213557).

#### Stimulus Calibration

Participants in Study 2 underwent the same stimulus calibration as that in Study 1.

#### Offset Analgesia Neuroimaging Protocol

Each participant lay supine on the MRI bed. The participant was asked to keep their eyes open throughout each task scan. The same thermode used in the calibration trials was secured to the left volar forearm using cohesive bandages. Before beginning, the participant was read the following instructions:

> *You will feel a hot, painful sensation on your forearm. As you feel it, focus on the intensity of your pain. Do not focus on the temperature itself*.

The heat stimulus protocol, identical to the one described in Study 1, began after the participant confirmed understanding the instructions.

#### Offset Analgesia Ratings Protocol

After completing their MRI scans, each participant lay supine on the bed of a mock MRI scanner, with their head on a cushion and a mirror in front of their face. The rating protocol for Study 2 followed the same procedures as Study 1.

*Preprocessing of Pain Rating Data*. Pain rating data from Study 2 were preprocessed using the procedures described in Study 1.

#### Neuroimaging

The participant lay supine in the bed of a clinical 3 T Siemens Magnetom Prisma whole-body scanner equipped with a 64-channel head/neck coil. The following protocols were collected:

- T1-weighted (T1w): Anatomical brain images were acquired using integrated parallel imaging techniques with the following parameters: voxel size = 1×1×1 mm^3^; TR/TE = 2.3 sec/2.40 ms; flip angle = 9°; in-plane resolution = 256 × 256; slices per volume = 176; field of view = 256 mm.
- T2*-weighted (BOLD): fMRIs were acquired with the following parameters: voxel size = 2×2×2 mm^3^; volumes = 325; multiband acceleration factor = 4; number of slices = 60; TR/TE = 1.83 sec/{0.0142, 0.03892, 0.06364, 0.08836 ms}; flip angle = 68°.

Two task fMRI scans were performed using the BOLD protocol. As described in the previous subsection, a heat stimulus was delivered to the volar forearm during each scan.

Preprocessing. Results included in this manuscript come from preprocessing performed using *fMRIPrep* 24.0.1 (^58,59^; RRID:SCR 016216), which is based on *Nipype* 1.8.6 (^60,61^; RRID:SCR 002502).

##### Anatomical data preprocessing

A total of 1 T1w images were found within the input BIDS dataset. The T1w image was corrected for intensity non-uniformity (INU) with N4BiasFieldCorrection ^62^, distributed with ANTs 2.5.1 (^63^, RRID:SCR 004757), and used as T1w-reference throughout the workflow. The T1w-reference was then skull-stripped with a *Nipype* implementation of the antsBrainExtraction.sh workflow (from ANTs), using OASIS30ANTs as target template. Brain tissue segmentation of cerebrospinal fluid (CSF), white-matter (WM) and gray-matter (GM) was performed on the brain-extracted T1w using fast (FSL (version unknown), RRID:SCR 002823, ^64^). Brain surfaces were reconstructed using recon-all (FreeSurfer 7.3.2, RRID:SCR 001847, ^65^), and the brain mask estimated previously was refined with a custom variation of the method to reconcile ANTs-derived and FreeSurfer-derived segmentations of the cortical gray-matter of Mindboggle (RRID:SCR 002438, ^66^). Volume-based spatial normalization to two standard spaces (MNI152NLin6Asym, MNI152NLin2009cAsym) was performed through nonlinear registration with antsRegistration (ANTs 2.5.1), using brain-extracted versions of both T1w reference and the T1w template. The following templates were were selected for spatial normalization and accessed with *TemplateFlow* (24.2.0, ^67^): *FSL’s MNI ICBM 152 non-linear 6th Generation Asymmetric Average Brain Stereotaxic Registration Model* [^68^, RRID:SCR 002823; TemplateFlow ID: MNI152NLin6Asym], *ICBM 152 Nonlinear Asymmetrical template version 2009c* [^69^, RRID:SCR 008796; TemplateFlow ID: MNI152NLin2009cAsym].

##### Functional data preprocessing

Before beginning fMRI preprocessing, the raw echos were independently denoised using NOise Reduction with DIstribution Corrected (NORDIC) PCA, which aims to reduce thermal noise ^70^. Extensive pilot testing revealed that this improved functional connectivity metrics in healthy participants and decreased temporal signal-to-noise ratios in participants and a phantom.

For each of the 1 BOLD runs found per subject (across all tasks and sessions), the following preprocessing was performed. First, a reference volume was generated from the shortest echo of the BOLD run, using a custom methodology of fMRIPrep, for use in head motion correction. Head-motion parameters with respect to the BOLD reference (transformation matrices and six corresponding rotation and translation parameters) are estimated before any spatiotemporal filtering using mcflirt (FSL, ^71^). The BOLD reference was then co-registered to the T1w reference using bbregister (FreeSurfer), which implements boundary-based registration (Greve and Fischl, 2009). Co-registration was configured with six degrees of freedom. The four echos were optimally combined. Several confounding time series were calculated using the *preprocessed BOLD*: framewise displacement (FD),

DVARS, and three region-wise global signals. FD was computed using two formulations following Power (absolute sum of relative motions, ^72^) and Jenkinson (relative root mean square displacement between affines, ^71^). FD and DVARS are calculated for each functional run, both using their implementations in *Nipype* (following the definitions by Power *et al*. ^72^). The three global signals are extracted within the CSF, the WM, and the whole-brain masks. Additionally, a set of physiological regressors were extracted to allow for component-based noise correction (*CompCor*, ^73^). Principal components are estimated after high-pass filtering the *preprocessed BOLD* time-series (using a discrete cosine filter with 128s cut-off) for the two *CompCor* variants: temporal (tCompCor) and anatomical (aCompCor). tCompCor components are then calculated from the top 2% variable voxels within the brain mask. For aCompCor, three probabilistic masks (CSF, WM, and combined CSF+WM) are generated in anatomical space. The implementation differs from that of Behzadi *et al*. ^73^ in that instead of eroding the masks by 2 pixels on BOLD space, a mask of pixels likely containing a volume fraction of GM is subtracted from the aCompCor masks. This mask is obtained by dilating a GM mask extracted from the FreeSurfer’s *aseg* segmentation, and it ensures components are not extracted from voxels containing a minimal fraction of GM. Finally, these masks are resampled into BOLD space and binarized by thresholding at 0.99 (as in the original implementation). Components are also calculated separately within the WM and CSF masks. For each CompCor decomposition, the *k* components with the largest singular values are retained, such that the retained components’ time series are sufficient to explain 50 percent of variance across the nuisance mask (CSF, WM, combined, or temporal). The remaining components are dropped from consideration. The head-motion estimates calculated in the correction step were also placed within the corresponding confounds file. The confound time series derived from head motion estimates and global signals was expanded by including temporal derivatives and quadratic terms for each ^74^. Frames that exceeded a threshold of 0.5 mm FD or 1.5 standardized DVARS were annotated as motion outliers. Additional nuisance time series are calculated by means of principal components analysis of the signal found within a thin band (*crown*) of voxels around the edge of the brain, as proposed by Patriat et al. ^75^. All resamplings can be performed with *a single interpolation step* by composing all the pertinent transformations (*i*.*e*., head-motion transform matrices, susceptibility distortion correction when available, and co-registrations to anatomical and output spaces). Gridded (volumetric) resamplings were performed using nitransforms, configured with cubic B-spline interpolation.

Many internal operations of *fMRIPrep* use *Nilearn* 0.10.4 (^76^, RRID:SCR 001362), mostly within the functional processing workflow. For more details of the pipeline, see the section corresponding to workflows in *fMRIPrep*’s documentation.

#### Analyses

Noxious heat stimulus profiles, their associated pain ratings, and the preprocessed BOLD signals were imported into R for analysis.

#### Valence Competition Model

The valence competition model was fit to the pain ratings from each participant using the same methods described in Study 1. The posterior estimates of the punishment and reward time series were used to model NAc BOLD signals (see below).

Convergence issues were encountered for three participants. Upon closer inspection, there were two potential issues, and each was remedied:

1. There were low-frequency drifts in the baseline ratings, likely attributable to mechanical shifts in the finger-span potentiometer along the participants’ fingers. This drift was remedied by modeling the baseline ratings (*i*.*e*., periods when the stimulus was 36 °C) over time using a generalized additive model with a thin-plate regression spline^77-79^ with a *k* = 5 dimension basis and subtracting the model predictions from the observed pain rating time series, akin to a high-pass filter that only relies on periods where stationarity can be reasonably assumed. Small negative values resulting from this correction were rounded up to zero.
2. The posterior reward time series contained negative values, which should not have been possible given the functional form of the model. The posterior parameter estimates for *λ*_*r*_ were very high for these individuals (*i*.*e*., > 10 s^−1^), which caused the Euler method to overshoot. Since time constants below 100 ms strain credulity given the nature of the rating task, the rate constants were constrained to be below 10 s^−1^.

#### General Linear Models

General linear models were fit to explain the BOLD time series from the offset analgesia task fMRI scans. Each model included the following as nuisance regressors: Legendre polynomials up to the 4^th^ degree (5 regressors, including the intercept), five aCompCor components (5 regressors), head motion translations (3 regressors), and head motion rotations (3 regressors). Since it has been suggested that aCompCor captures both physiological and nonphysiological noise ^73^, it was assumed that including the aCompCor components as nuisance regressors would adjust for these noise sources.

Temporal regression was performed to explain NAc activation dynamics. NAc was expected to have (a) noisy signals since it is a deep structure that is adjacent to a ventricle and (b) spatially heterogeneous activation. Averaging the entire NAc would address (a) at the expense of losing potentially important information due to (b). In contrast, analyzing each voxel independently would address (b) at the expense of (a). As a middle ground, the temporal regression parameters were constrained by a linear spatial manifold,

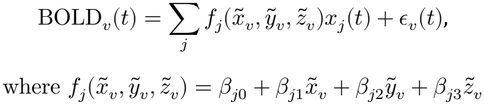

and BOLD_*v*_(*t*) is the BOLD signal at time *t* in voxel *v*, which has coordinates 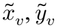, and 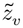. Inferences concerning the *j*^th^ predictor *x*_*j*_ could then be made on the manifold *f*_*j*_(*⋅*) rather than on individual voxels. Note, the coordinates 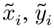, and 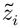 were centered before analysis, allowing *β*_*j*0_ to be interpreted as the parameter associated with the center of NAc, and the other estimates—*β*_*j*1_, *β*_*j*2_, and *β*_*j*3_ represent the change in the estimate for each voxel (not millimeter) in the *x, y*, and *z* directions, respectively. The BOLD signal was *z*-scored, and the explanatory regressors were normalized to their maximum before performing OLS.

Using this spatially constrained general linear model, we mapped the punishment and reward time series onto NAc. Since these time series were precisely estimated, their error was considered negligible. Both time series were convolved with the HRF and included as explanatory variables.

Since each participant had two scans and thus two sets of parameter estimates, the parameters from each participant were averaged across the two scans. Group-level statistics were calculated by averaging the parameters across participants. These parameters were bootstrapped 2,000 times to calculate standard errors (SE) and bias-corrected and accelerated 90% compatibility (or confidence) intervals (CI). Null distributions were generated by randomly flipping the signs of the parameters for each participant, and *P*-values were calculated from these distributions.

### 4.4 Study 3: Pharmacological cross-over experiment

#### Overview

Each participant visited the lab twice, with the order of their visits randomized by the pharmacy. During one visit, participants received 0.35 mg *⋅* kg^−1^ methylphenidate—enough to occupy *≥* 50% of DA transporters ^50^—and during the other visit, they received a placebo. Both the participants and investigators were blinded. After consuming the pill, psychophysics was performed to assess offset analgesia responses, which were then compared between the drug conditions.

The primary aim of this study was to assess the effect of methylphenidate (relative to placebo) on offset analgesia dynamics, quantified using the rate parameters of the valence competition model (NCT05669924). If the valence competition model underpins offset analgesia, then the increase in DA availability from methylphenidate should decrease the rate constants, prolonging offset analgesia relative to placebo.

#### Participants

Fourteen (10 male, 4 female) healthy participants (age = 26 ± 4 years) were recruited. All participants were required to be between the ages of 18 and 65 years; able to proficiently read, speak, and understand English to complete the questionnaires and follow directions; and healthy, including 1) pain-free without a history of chronic pain; 2) free from neurological impairment and psychiatric illness, including anxiety, tension/agitation, Tourette’s, and motor tics; 3) free from substance abuse disorder; 4) free from glaucoma; 5) free from heart conditions; 6) are not taking monoamine oxidase inhibitors; and 7) have a BMI under 30 kg *⋅* m^−2^. Participants were pre-screened by the study physician to avoid drug contraindications. Participants completed informed consent before beginning (Northwestern University, STU00213557).

#### Psychophysics

Heat stimuli were delivered to the volar forearm of each participant at three points during the experiment. First, the heat stimuli were calibrated for each participant to prevent undue pain during the experiment. After the calibration, the heat stimulation protocol was applied during a baseline period, during which the participant sat in a chair in a room separated from the investigators. Finally, the stimulation protocol was applied after the participant consumed the drug (or placebo), during which the participant sat in a chair in a room separated from the investigators.

#### Stimulus Calibration

Participants in Study 3 underwent the same stimulus calibration as that in Study 1.

#### Offset Analgesia Ratings Protocol

The offset analgesia protocol was performed four times during each session. The first two protocols were performed before the drug (or placebo) was administered, and the second two protocols were performed ∼ 50 min after the drug (or placebo) was administered.

Each participant sat in a chair, separated from the investigators by a door. The rating procedures followed those described in Studies 1 and 2.

Each of the two offset analgesia protocols or “stimulus trains” consisted of five distinct stimulations with inter-stimulus intervals of 45 ± 5 sec. The stimuli within each stimulus train differed from those in previous studies. First, two heat stimulus blocks intended to induce offset analgesia were delivered, both of which contained three periods: *t*_1_, *t*_2_, and *t*_3_:

- Stimulus block A: During *t*_1_, *T*_1_ was delivered for 20 sec; during *t*_2_, *T*_2_ was delivered for 5 sec; and during *t*_3_, *T*_1_ was delivered for 45 sec (**Figure 1a,b**). This is the same stimulus block that was used in chapter 2 and chapter 3. This was intended to induce a more subtle offset analgesia response and thus has a shorter recovery time ^9,80^.
- Stimulus block B: During *t*_1_, *T*_1_ was delivered for 20 sec; during *t*_2_, *T*_2_ was delivered for 15 sec; and during *t*_3_, *T*_1_ was delivered for 60 sec (**Figure 1a,b**). This was intended to induce a larger offset analgesia response and have enough time to capture the recovery.

Two cohorts of participants received different sets of stimulus blocks. The first cohort of participants (*n* = 4) received a 30 sec of *T*_2_, followed by four repeats of stimulus block A, with inter-stimulus intervals of 45 ± 5 sec. However, the offset analgesia response to the stimulus was very subtle. Thus, in the second cohort (*n* = 10), two repetitions of stimulus block A were replaced with stimulus block B; the order was randomized.

During the offset analgesia protocol, eVAS pain ratings were collected at 200 Hz (D/A Box, QST.Lab, Strasbourg, France) using a custom data collection program (LabVIEW, National Instruments, Austin, TX).

#### Preprocessing of Pain Rating Data

Pain rating data from Study 3 were preprocessed using the procedures described in Study 1.

#### Statistical Analyses

Four separate analyses were performed to evaluate the effects of methylphenidate on offset analgesia: one based on the valence competition model and three based on nonparametric evaluations of the recovery (*t*_3_) time period. All analyses relied on the two post-consumption measures from each visit—the post-placebo ratings are the counterfactual to the post-methylphenidate ratings. The baseline data necessitate additional modeling assumptions and will not be used here.

#### Valence Competition Model Parameters

Methylphenidate is a DA reuptake inhibitor that increases the duration that DA is available in each synapse. If DA is available for longer and offset analgesia depends on DA, then the rate constant of the firing decay would decrease. To this, the model was re-parameterized,

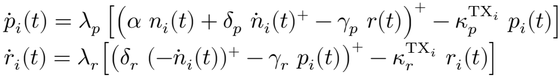

where TX_*i*_ = 0 if the participant received a placebo and TX_*i*_ = 1 if the participant received methylphenidate before trial *i*. The effects of methylphenidate on the decay rates are estimated by *κ*_*p*_ and *κ*_*r*_ for the punishment and reward time series, respectively, which are the parameters of interest and can be interpreted as the multiplicative (or relative) effect of methylphenidate on the decay rate. It was assumed that the other model parameters would not be affected by methylphenidate. *κ*’s received the following prior:

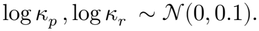

The model was fit in Stan. After fitting the models and obtaining the posteriors of *κ*_*p*_ and *κ*_*r*_, the mean estimates and their error variance-covariance structure were pooled via a random effects multivariate meta-analysis in metafor ^81^. Since there were only two parameters, the variance-covariance structure of the random effects was permitted to be unstructured (3 parameters). The pooled parameters, along with their uncertainty and heterogeneity estimates, were used for inference.

Offset Analgesia Recovery Dynamics. The recovery dynamics of offset analgesia were analyzed using three different nonparametric approaches. Each approach is based on the time series of pain ratings reported during the *t*_3_ period. We averaged over the blocks and calculated the difference (methylphenidate minus placebo) time series for each participant and then calculated the mean difference for each point in time, which was used in the following analyses:

- Difference over time: Null distributions were calculated by randomly sign-flipping each participant’s difference time series before averaging, and this was repeated 2,000 times. The null time curves were then plotted against the observed mean difference time series to depict how compatible the observed differences between methylphenidate and placebo pain ratings were with the null at each point during the recovery period.
- Mean difference: The mean difference time series was averaged across time, collapsing the time series into a scalar. The null distributions, calculated in the “difference over time” analysis, were also averaged to create null distributions, from which *P*-values were calculated.
- Root mean squared difference (RMSD): Because differences in recovery dynamics may result in similar means, RMSDs were also examined. Like the mean difference analysis, the null distributions of the RMSDs were also calculated from the permuted (or sign-flipped) difference time series, from which *P*-values were calculated.

## REFERENCES

1. Woolf, C.J., and Ma, Q. (2007). Nociceptors--noxious stimulus detectors. Neuron 55, 353–364. 10.1016/j.neuron.2007.07.016.

2. Tracey, W.D., Jr. (2017). Nociception. Curr Biol 27, R129–R133. 10.1016/j.cub.2017.01.037.

3. Ma, Q. (2022). A functional subdivision within the somatosensory system and its implications for pain research. Neuron 110, 749–769. 10.1016/j.neuron.2021.12.015.

4. Sherrington, C.S. (1906). The integrative action of the nervous system (C. Scribner’s Sons).

5. Sherrington, C.S. (1903). Qualitative difference of spinal reflex corresponding with qualitative difference of cutaneous stimulus. J Physiol 30, 39–46. 10.1113/jphysiol.1903.sp000980.

6. Nagase, M., Mikami, K., and Watabe, A.M. (2019). Parabrachial-to-amygdala control of aversive learning. Current Opinion in Behavioral Sciences 26, 18–24. 10.1016/j.cobeha.2018.08.005.

7. Fordyce, W.E. (1982). A behavioural perspective on chronic pain. Br J Clin Psychol 21 (Pt 4), 313–320. 10.1111/j.2044-8260.1982.tb00569.x.

8. Grill, J.D., and Coghill, R.C. (2002). Transient analgesia evoked by noxious stimulus offset. J Neurophysiol 87, 2205–2208. 10.1152/jn.00730.2001.

9. Petre, B., Tetreault, P., Mathur, V.A., Schurgin, M.W., Chiao, J.Y., Huang, L., and Apkarian, A.V. (2017). A central mechanism enhances pain perception of noxious thermal stimulus changes. Sci Rep 7, 3894. 10.1038/s41598-017-04009-9.

10. Ratliff, F. (1965). Mach bands: quantitative studies on neural networks in the retina (Holden-Day).

11. Cervero, F. (2012). Understanding pain : exploring the perception of pain (MIT Press).

12. Basbaum, A.I., and Fields, H.L. (1984). Endogenous pain control systems: brainstem spinal pathways and endorphin circuitry. Annu Rev Neurosci 7, 309–338. 10.1146/annurev.ne.07.030184.001521.

13. Fields, H.L., and Basbaum, A.I. (1978). Brainstem control of spinal pain-transmission neurons. Annu Rev Physiol 40, 217–248. 10.1146/annurev.ph.40.030178.001245.

14. Martucci, K.T., Eisenach, J.C., Tong, C., and Coghill, R.C. (2012). Opioid-independent mechanisms supporting offset analgesia and temporal sharpening of nociceptive information. Pain 153, 1232–1243. 10.1016/j.pain.2012.02.035.

15. Niesters, M., Hoitsma, E., Sarton, E., Aarts, L., and Dahan, A. (2011). Offset analgesia in neuropathic pain patients and effect of treatment with morphine and ketamine. Anesthesiology 115, 1063–1071. 10.1097/ALN.0b013e31822fd03a.

16. Hermans, L., Calders, P., Van Oosterwijck, J., Verschelde, E., Bertel, E., and Meeus, M. (2016). An Overview of Offset Analgesia and the Comparison with Conditioned Pain Modulation: A Systematic Literature Review. Pain Physician 19, 307–326.

17. Sprenger, C., Stenmans, P., Tinnermann, A., and Buchel, C. (2018). Evidence for a spinal involvement in temporal pain contrast enhancement. Neuroimage 183, 788–799. 10.1016/j.neuroimage.2018.09.003.

18. Houk, J.C., Davis, J.L., and Beiser, D.G. (1994). A Model of How the Basal Ganglia Generate and Use Neural Signals That Predict Reinforcement. In Models of Information Processing in the Basal Ganglia, (MIT Press), pp. 249–270.

19. Navratilova, E., Atcherley, C.W., and Porreca, F. (2015). Brain Circuits Encoding Reward from Pain Relief. Trends Neurosci 38, 741–750. 10.1016/j.tins.2015.09.003.

20. Brischoux, F., Chakraborty, S., Brierley, D.I., and Ungless, M.A. (2009). Phasic excitation of dopamine neurons in ventral VTA by noxious stimuli. Proc Natl Acad Sci U S A 106, 4894–4899. 10.1073/pnas.0811507106.

21. Baliki, M.N., Geha, P.Y., Fields, H.L., and Apkarian, A.V. (2010). Predicting value of pain and analgesia: nucleus accumbens response to noxious stimuli changes in the presence of chronic pain. Neuron 66, 149–160. 10.1016/j.neuron.2010.03.002.

22. Becerra, L., and Borsook, D. (2008). Signal valence in the nucleus accumbens to pain onset and offset. Eur J Pain 12, 866–869. 10.1016/j.ejpain.2007.12.007.

23. Berridge, K.C., and Robinson, T.E. (1998). What is the role of dopamine in reward: hedonic impact, reward learning, or incentive salience? Brain Res Brain Res Rev 28, 309–369. 10.1016/s0165-0173(98)00019-8.

24. de Jong, J.W., Afjei, S.A., Pollak Dorocic, I., Peck, J.R., Liu, C., Kim, C.K., Tian, L., Deisseroth, K., and Lammel, S. (2019). A Neural Circuit Mechanism for Encoding Aversive Stimuli in the Mesolimbic Dopamine System. Neuron 101, 133–151 e137. 10.1016/j.neuron.2018.11.005.

25. Klawonn, A.M., and Malenka, R.C. (2018). Nucleus Accumbens Modulation in Reward and Aversion. Cold Spring Harb Symp Quant Biol 83, 119–129. 10.1101/sqb.2018.83.037457.

26. Lammel, S., Lim, B.K., and Malenka, R.C. (2014). Reward and aversion in a heterogeneous midbrain dopamine system. Neuropharmacology 76 Pt B, 351–359. 10.1016/j.neuropharm.2013.03.019.

27. Lammel, S., Lim, B.K., Ran, C., Huang, K.W., Betley, M.J., Tye, K.M., Deisseroth, K., and Malenka, R.C. (2012). Input-specific control of reward and aversion in the ventral tegmental area. Nature 491, 212–217. 10.1038/nature11527.

28. Verharen, J.P.H., Zhu, Y., and Lammel, S. (2020). Aversion hot spots in the dopamine system. Curr Opin Neurobiol 64, 46–52. 10.1016/j.conb.2020.02.002.

29. Yang, H., de Jong, J.W., Cerniauskas, I., Peck, J.R., Lim, B.K., Gong, H., Fields, H.L., and Lammel, S. (2021). Pain modulates dopamine neurons via a spinal-parabrachial-mesencephalic circuit. Nat Neurosci 24, 1402–1413. 10.1038/s41593-021-00903-8.

30. Yang, H., de Jong, J.W., Tak, Y., Peck, J., Bateup, H.S., and Lammel, S. (2018). Nucleus Accumbens Subnuclei Regulate Motivated Behavior via Direct Inhibition and Disinhibition of VTA Dopamine Subpopulations. Neuron 97, 434–449 e434. 10.1016/j.neuron.2017.12.022.

31. Azcorra, M., Gaertner, Z., Davidson, C., He, Q., Kim, H., Nagappan, S., Hayes, C.K., Ramakrishnan, C., Fenno, L., Kim, Y.S., et al. (2023). Unique functional responses differentially map onto genetic subtypes of dopamine neurons. Nat Neurosci. 10.1038/s41593-023-01401-9.

32. Cai, L.X., Pizano, K., Gundersen, G.W., Hayes, C.L., Fleming, W.T., Holt, S., Cox, J.M., and Witten, I.B. (2020). Distinct signals in medial and lateral VTA dopamine neurons modulate fear extinction at different times. Elife 9. 10.7554/eLife.54936.

33. Heymann, G., Jo, Y.S., Reichard, K.L., McFarland, N., Chavkin, C., Palmiter, R.D., Soden, M.E., and Zweifel, L.S. (2020). Synergy of Distinct Dopamine Projection Populations in Behavioral Reinforcement. Neuron 105, 909–920 e905. 10.1016/j.neuron.2019.11.024.

34. Parker, N.F., Cameron, C.M., Taliaferro, J.P., Lee, J., Choi, J.Y., Davidson, T.J., Daw, N.D., and Witten, I.B. (2016). Reward and choice encoding in terminals of midbrain dopamine neurons depends on striatal target. Nat Neurosci 19, 845–854. 10.1038/nn.4287.

35. Poulin, J.F., Gaertner, Z., Moreno-Ramos, O.A., and Awatramani, R. (2020). Classification of Midbrain Dopamine Neurons Using Single-Cell Gene Expression Profiling Approaches. Trends Neurosci 43, 155–169. 10.1016/j.tins.2020.01.004.

36. Poulin, J.F., Tasic, B., Hjerling-Leffler, J., Trimarchi, J.M., and Awatramani, R. (2016). Disentangling neural cell diversity using single-cell transcriptomics. Nat Neurosci 19, 1131–1141. 10.1038/nn.4366.

37. Leknes, S., and Tracey, I. (2008). A common neurobiology for pain and pleasure. Nat Rev Neurosci 9, 314–320. 10.1038/nrn2333.

38. Seymour, B., O’Doherty, J.P., Koltzenburg, M., Wiech, K., Frackowiak, R., Friston, K., and Dolan, R. (2005). Opponent appetitive-aversive neural processes underlie predictive learning of pain relief. Nat Neurosci 8, 1234–1240. 10.1038/nn1527.

39. Tye, K.M. (2018). Neural Circuit Motifs in Valence Processing. Neuron 100, 436–452. 10.1016/j.neuron.2018.10.001.

40. de Jong, J.W., Liang, Y., Verharen, J.P.H., Fraser, K.M., and Lammel, S. (2024). State and rate-of-change encoding in parallel mesoaccumbal dopamine pathways. Nat Neurosci 27, 309–318. 10.1038/s41593-023-01547-6.

41. Millan, M.J. (2002). Descending control of pain. Prog Neurobiol 66, 355–474.

42. Cecchi, G.A., Huang, L., Hashmi, J.A., Baliki, M., Centeno, M.V., Rish, I., and Apkarian, A.V. (2012). Predictive dynamics of human pain perception. PLoS Comput Biol 8, e1002719. 10.1371/journal.pcbi.1002719.

43. Ramne, M., and Sensinger, J. (2024). A Computational Framework for Understanding the Impact of Prior Experiences on Pain Perception and Neuropathic Pain. PLoS Comput Biol 20, e1012097. 10.1371/journal.pcbi.1012097.

44. Marder, E., and Taylor, A.L. (2011). Multiple models to capture the variability in biological neurons and networks. Nat Neurosci 14, 133–138. 10.1038/nn.2735.

45. Kim, J., Pignatelli, M., Xu, S., Itohara, S., and Tonegawa, S. (2016). Antagonistic negative and positive neurons of the basolateral amygdala. Nat Neurosci 19, 1636–1646. 10.1038/nn.4414.

46. Piantadosi, S.C., Zhou, Z.C., Pizzano, C., Pedersen, C.E., Nguyen, T.K., Thai, S., Stuber, G.D., and Bruchas, M.R. (2023). Holographic stimulation of opposing amygdala ensembles bidirectionally modulates valence-specific behavior via mutual inhibition. Neuron. 10.1016/j.neuron.2023.11.007.

47. Baliki, M.N., Mansour, A., Baria, A.T., Huang, L., Berger, S.E., Fields, H.L., and Apkarian, A.V. (2013). Parceling human accumbens into putative core and shell dissociates encoding of values for reward and pain. J Neurosci 33, 16383–16393. 10.1523/JNEUROSCI.1731-13.2013.

48. Volkow, N.D., Ding, Y.S., Fowler, J.S., Wang, G.J., Logan, J., Gatley, J.S., Dewey, S., Ashby, C., Liebermann, J., Hitzemann, R., and et al. (1995). Is methylphenidate like cocaine? Studies on their pharmacokinetics and distribution in the human brain. Arch Gen Psychiatry 52, 456–463. 10.1001/archpsyc.1995.03950180042006.

49. Volkow, N.D., Wang, G., Fowler, J.S., Logan, J., Gerasimov, M., Maynard, L., Ding, Y., Gatley, S.J., Gifford, A., and Franceschi, D. (2001). Therapeutic doses of oral methylphenidate significantly increase extracellular dopamine in the human brain. J Neurosci 21, RC121.

50. Volkow, N.D., Wang, G.J., Fowler, J.S., Gatley, S.J., Logan, J., Ding, Y.S., Hitzemann, R., and Pappas, N. (1998). Dopamine transporter occupancies in the human brain induced by therapeutic doses of oral methylphenidate. Am J Psychiatry 155, 1325–1331. 10.1176/ajp.155.10.1325.

51. Friston, K.J., Jezzard, P., and Turner, R. (1994). Analysis of functional MRI time-series. Human Brain Mapping 1, 153–171. 10.1002/hbm.460010207.

52. Dale, A.M., and Buckner, R.L. (1997). Selective averaging of rapidly presented individual trials using fMRI. Hum Brain Mapp 5, 329–340. 10.1002/(SICI)1097-0193(1997)5:5<329::AID-HBM1>3.0.CO;2-5.

53. Seymour, B., O’Doherty, J.P., Dayan, P., Koltzenburg, M., Jones, A.K., Dolan, R.J., Friston, K.J., and Frackowiak, R.S. (2004). Temporal difference models describe higher-order learning in humans. Nature 429, 664–667. 10.1038/nature02581.

54. O’Doherty, J.P., Hampton, A., and Kim, H. (2007). Model-based fMRI and its application to reward learning and decision making. Ann N Y Acad Sci 1104, 35–53. 10.1196/annals.1390.022.

55. Mancini, F., Zhang, S., and Seymour, B. (2022). Computational and neural mechanisms of statistical pain learning. Nat Commun 13, 6613. 10.1038/s41467-022-34283-9.

56. Treede, R.D., Meyer, R.A., Raja, S.N., and Campbell, J.N. (1995). Evidence for two different heat transduction mechanisms in nociceptive primary afferents innervating monkey skin. J Physiol 483 ( Pt 3), 747–758. 10.1113/jphysiol.1995.sp020619.

57. Stan Modeling Language Users Guide and Reference Manual (2021). (Stan Development Team).

58. Esteban, O., Markiewicz, C.J., Blair, R.W., Moodie, C.A., Isik, A.I., Erramuzpe, A., Kent, J.D., Goncalves, M., DuPre, E., Snyder, M., et al. (2019). fMRIPrep: a robust preprocessing pipeline for functional MRI. Nat Methods 16, 111–116. 10.1038/s41592-018-0235-4.

59. Esteban, O., Blair, R., Markiewicz, C.J., Berleant, S.L., Moodie, C., Ma, F., Isik, A.I., Erramuzpe, A., Kent, J.D., Goncalves, M., et al. (2018). fMRIPrep.

60. Gorgolewski, K., Burns, C.D., Madison, C., Clark, D., Halchenko, Y.O., Waskom, M.L., and Ghosh, S.S. (2011). Nipype: a flexible, lightweight and extensible neuroimaging data processing framework in python. Front Neuroinform 5, 13. 10.3389/fninf.2011.00013.

61. Gorgolewski, K.J., Esteban, O., Markiewicz, C.J., Ziegler, E., Ellis, D.G., Notter, M.P., Jarecka, D., Johnson, H., Burns, C., Manhães-Savio, A., et al. (2018). Nipype.

62. Tustison, N.J., Avants, B.B., Cook, P.A., Zheng, Y., Egan, A., Yushkevich, P.A., and Gee, J.C. (2010). N4ITK: improved N3 bias correction. IEEE Trans Med Imaging 29, 1310–1320. 10.1109/TMI.2010.2046908.

63. Avants, B.B., Epstein, C.L., Grossman, M., and Gee, J.C. (2008). Symmetric diffeomorphic image registration with cross-correlation: evaluating automated labeling of elderly and neurodegenerative brain. Med Image Anal 12, 26–41. 10.1016/j.media.2007.06.004.

64. Zhang, Y., Brady, M., and Smith, S. (2001). Segmentation of brain MR images through a hidden Markov random field model and the expectation-maximization algorithm. IEEE Trans Med Imaging 20, 45–57. 10.1109/42.906424.

65. Dale, A.M., Fischl, B., and Sereno, M.I. (1999). Cortical surface-based analysis. I. Segmentation and surface reconstruction. Neuroimage 9, 179–194. 10.1006/nimg.1998.0395.

66. Klein, A., Ghosh, S.S., Bao, F.S., Giard, J., Hame, Y., Stavsky, E., Lee, N., Rossa, B., Reuter, M., Chaibub Neto, E., and Keshavan, A. (2017). Mindboggling morphometry of human brains. PLoS Comput Biol 13, e1005350. 10.1371/journal.pcbi.1005350.

67. Ciric, R., Thompson, W.H., Lorenz, R., Goncalves, M., MacNicol, E.E., Markiewicz, C.J., Halchenko, Y.O., Ghosh, S.S., Gorgolewski, K.J., Poldrack, R.A., and Esteban, O. (2022). TemplateFlow: FAIR-sharing of multi-scale, multi-species brain models. Nat Methods 19, 1568–1571. 10.1038/s41592-022-01681-2.

68. Evans, A.C., Janke, A.L., Collins, D.L., and Baillet, S. (2012). Brain templates and atlases. Neuroimage 62, 911–922. 10.1016/j.neuroimage.2012.01.024.

69. Fonov, V.S., Evans, A.C., McKinstry, R.C., Almli, C.R., and Collins, D.L. (2009). Unbiased nonlinear average age-appropriate brain templates from birth to adulthood. NeuroImage 47. 10.1016/s1053-8119(09)70884-5.

70. Vizioli, L., Moeller, S., Dowdle, L., Akcakaya, M., De Martino, F., Yacoub, E., and Ugurbil, K. (2021). Lowering the thermal noise barrier in functional brain mapping with magnetic resonance imaging. Nat Commun 12, 5181. 10.1038/s41467-021-25431-8.

71. Jenkinson, M., Bannister, P., Brady, M., and Smith, S. (2002). Improved optimization for the robust and accurate linear registration and motion correction of brain images. Neuroimage 17, 825–841. 10.1016/s1053-8119(02)91132-8.

72. Power, J.D., Mitra, A., Laumann, T.O., Snyder, A.Z., Schlaggar, B.L., and Petersen, S.E. (2014). Methods to detect, characterize, and remove motion artifact in resting state fMRI. Neuroimage 84, 320–341. 10.1016/j.neuroimage.2013.08.048.

73. Behzadi, Y., Restom, K., Liau, J., and Liu, T.T. (2007). A component based noise correction method (CompCor) for BOLD and perfusion based fMRI. Neuroimage 37, 90–101. 10.1016/j.neuroimage.2007.04.042.

74. Satterthwaite, T.D., Elliott, M.A., Gerraty, R.T., Ruparel, K., Loughead, J., Calkins, M.E., Eickhoff, S.B., Hakonarson, H., Gur, R.C., Gur, R.E., and Wolf, D.H. (2013). An improved framework for confound regression and filtering for control of motion artifact in the preprocessing of resting-state functional connectivity data. Neuroimage 64, 240–256. 10.1016/j.neuroimage.2012.08.052.

75. Patriat, R., Reynolds, R.C., and Birn, R.M. (2017). An improved model of motion-related signal changes in fMRI. Neuroimage 144, 74–82. 10.1016/j.neuroimage.2016.08.051.

76. Abraham, A., Pedregosa, F., Eickenberg, M., Gervais, P., Mueller, A., Kossaifi, J., Gramfort, A., Thirion, B., and Varoquaux, G. (2014). Machine learning for neuroimaging with scikit-learn. Front Neuroinform 8, 14. 10.3389/fninf.2014.00014.

77. Wood, S.N. (2017). Generalized additive models : an introduction with R, Second edition. Edition (CRC Press/Taylor & Francis Group).

78. Wood, S.N. (2003). Thin plate regression splines. Journal of the Royal Statistical Society: Series B (Statistical Methodology) 65, 95–114. 10.1111/1467-9868.00374.

79. Wood, S.N. (2011). Fast Stable Restricted Maximum Likelihood and Marginal Likelihood Estimation of Semiparametric Generalized Linear Models. Journal of the Royal Statistical Society Series B: Statistical Methodology 73, 3–36. 10.1111/j.1467-9868.2010.00749.x.

80. Asplund, C.L., Kannangath, A., Long, V.J.E., and Derbyshire, S.W.G. (2021). Offset analgesia is reduced on the palm and increases with stimulus duration. Eur J Pain 25, 790–800. 10.1002/ejp.1710.

81. Viechtbauer, W. (2010). Conducting Meta-Analyses in R with the metafor Package. Journal of Statistical Software 36. 10.18637/jss.v036.i03.

