## Supplemental Tables for "The Role of Dopamine in Evoked Pain Dynamics"

**Table S1. Model Variables**

| Function | Units | Description |
| :---: | :---: | --- |
| $p(t)$ | eVAS (Pain, 0–1) | Punishment |
| $\dot{p}(t)$ | $\mathrm{eVAS\,s^{-1}}$ | Punishment time derivative |
| $r(t)$ | AU | Reward |
| $\dot{r}(t)$ | $\mathrm{s^{-1}}$ | Reward time derivative |
| $n(t)$ | $\mathrm{^{\circ}C}$ | Nociception |
| $\dot{n}(t)$ | $\mathrm{^{\circ}C\,s^{-1}}$ | Nociception time derivative |

**Table S2. Model Parameters**

| Parameter | Units | Description |
| :---: | :---: | --- |
| $\lambda_p$ | $s^{-1}$ | Punishment rate constant |
| $\lambda_r$ | $s^{-1}$ | Reward rate constant |
| $\alpha$ | $\mathrm{eVAS\,^{\circ}C^{-1}}$ | Effect of nociception on punishment |
| $\delta_p$ | $\mathrm{eVAS\ (^{\circ}C\,s^{-1})^{-1}}$ | Effect of increasing nociception on punishment |
| $\delta_r$ | $\mathrm{(^{\circ}C\,s^{-1})^{-1}}$ | Effect of decreasing nociception on reward |
| $\gamma_p$ | eVAS | Inhibitory effect of reward on punishment |
| $\gamma_r$ | $\mathrm{eVAS^{-1}}$ | Inhibitory effect of punishment on reward |

**Table S3. Priors for the Parameters of the Valence Competition Model**

| Parameter | Prior | Rationale |
|:---:|:---:|:---|
| $\theta$ | $\mathcal{N}(42, 0.25)$ | 1 °C above the C fiber threshold (Treede et al., 1995) |
| $\log \lambda_p$ | $\mathcal{N}(-1.6, 0.1)$ | Latency to peak is $\sim 4\tau$ (Morin and Bushnell, 1998) |
| $\log \lambda_r$ | $\mathcal{N}(-0.3, 0.1)$ | Latency to cessation is $\sim 4\tau$ (Morin and Bushnell, 1998) |
| $\log \alpha$ | $\mathcal{N}(-4, 0.5)$ | Effect of $\Delta 1\,^\circ\mathrm{C}$ on pain eVAS (Petre et al., 2017) |
| $\log \delta_p$ | $\mathcal{N}(0, 0.5)$ | Large values, dampened by the rate constant $\lambda_p$ |
| $\log \delta_r$ | $\mathcal{N}(0, 0.5)$ | Large values, dampened by the rate constant $\lambda_r$ |
| $\gamma_p$ | 1 (fixed) | Arbitrary |
| $\gamma_r$ | 1 (fixed) | Increases interpretability by equating scales |
| $\log \beta_0$ | $\mathcal{N}(-5, 0.5)$ | Small error when there is little to no pain |
| $\log \beta_1$ | $\mathcal{N}(-2, 0.5)$ | Error increases to $\pm 0.1$ with high pain (eVAS = 0.8/1) |

$\tau$ = time constant.
